# Toward shorter metabolic tests: A simulation study using calibration-informed Bayesian estimation and uncertainty-based stopping

**DOI:** 10.64898/2026.12.04.771511

**Authors:** Andrew J. Ries, Katherine M. Steele, Michael H. Schwartz

## Abstract

Conventional metabolic testing typically requires several minutes of walking before oxygen consumption stabilizes, limiting repeated assessments and testing in individuals with reduced walking capacity. We investigated whether calibration-informed Bayesian estimation and uncertainty-based stopping could shorten walking trials while maintaining accurate steady-state estimates. We generated paired synthetic breath-by-breath calibration and evaluation trials for 100 simulated individuals using a dual-exponential model of oxygen-uptake kinetics. Calibration-derived estimates of individual oxygen-uptake time constants were incorporated as informative priors to improve steady-state estimation during subsequent trials under different walking conditions. Evaluation trials were analyzed using progressively longer portions of walking data (30–300 seconds), and posterior credible interval width was empirically calibrated against known estimation error to identify when estimates were expected to meet a prespecified acceptable absolute error of 1.5 ml·min^−1^·kg^−1^.

Calibrating individual oxygen-uptake time constants improved steady-state estimation from shortened walking trials, with most benefits achieved using 3–4 minutes of calibration. Using an uncertainty-based stopping rule requiring two consecutive observations below the calibrated threshold, 63.3% of evaluations stopped before 120 seconds following 4 minutes of calibration, compared with 33.7% without calibration. At stopping, 98.5% of estimates met the prespecified acceptable-error threshold, with similar performance during participant-level cross-validation. For a hypothetical 10-condition protocol, this approach could reduce total walking time from 50 minutes (10 five-minute trials) to approximately 19 minutes (62% reduction).

Unlike fixed-duration protocols, uncertainty-based stopping adapts evaluation duration to each estimate, allowing testing to stop as soon as sufficient accuracy is expected while continuing longer when uncertainty remains high. These simulation results support the potential to reduce repeated-condition metabolic testing time, pending validation with measured data.

## 1. Introduction

A practical limitation in the study of walking energetics is that conventional protocols using indirect calorimetry often require oxygen consumption (V̇O_2_) to stabilize before a steady-state measurement can be made. Typically, participants walk for at least 5 minutes, after which steady-state V̇O_2_ is estimated by averaging the final stabilized portion of the trial [1–4]. Although steady state may also be identified using formal statistical criteria [4], these approaches still generally require participants to continue walking until the metabolic response has stabilized.

This stabilization requirement presents challenges for individuals with limited walking capacity and for protocols involving repeated testing across multiple conditions. Prolonged metabolic trials increase participant burden and may bias study samples toward individuals who can better tolerate extended walking, potentially excluding those with greater mobility limitations. Testing duration is also a practical constraint for applications such as orthotic tuning, assistive-device evaluation, treadmill adaptation, and human-in-the-loop optimization [5–9]. Even when individual trials are well tolerated, repeated measurements can substantially increase testing time and participant effort. Methods capable of accurately estimating steady-state V̇O_2_ from shorter walking trials could improve the feasibility of these protocols while reducing participant burden.

Considerable progress has been made toward reducing the duration of walking data needed for metabolic testing. Several approaches use mathematical models of the early transient oxygen-uptake response to estimate the eventual steady-state V̇O_2_ before it is directly observed [9–11]. These methods commonly use single-exponential limited-growth models characterized by a single time constant (τ), which describes the rate at which V̇O_2_ approaches steady state. However, the physiological oxygen-uptake response includes both an initial fast cardiodynamic (Phase I) response and a slower primary metabolic (Phase II) response [12]. Conventional single-exponential models typically either exclude Phase I or represent the combined Phase I and Phase II responses using a single time constant [13–15]. Although these simplifications can improve computational efficiency, they may limit the model’s ability to characterize the oxygen-uptake response, particularly when only the early transient data are available.

A separate consideration is how well these models account for individual differences in oxygen-uptake kinetics. Many shortened-testing approaches rely on fixed, population-average time constants [9,10]. However, oxygen-uptake kinetics vary among individuals and can differ systematically between clinical and typically developing populations [16]. More recent approaches have incorporated individualized kinetic estimates or population-informed statistical methods to improve estimation performance [11,17–19]. These approaches demonstrate the potential value of incorporating individualized information into metabolic models, particularly when the goal is to accurately estimate steady-state V̇O_2_ using as little data as possible.

A final major challenge in minimizing metabolic testing duration is determining when sufficient data have been collected to stop the test. Existing shortened-testing methods have generally relied on fixed evaluation durations selected based on previously established model performance [9]. However, demonstrating acceptable estimation accuracy across a group does not establish that an individual estimate is sufficiently accurate for a particular participant or condition. Furthermore, fixed-duration protocols require all participants to complete the same trial duration, even when some could have stopped earlier while others may require additional data. Although previous methods have improved the ability to estimate steady-state V̇O_2_ from shortened trials, an important opportunity remains to use estimation uncertainty to guide testing duration. By monitoring uncertainty as data accumulate, testing could be stopped when a prespecified level of performance is expected to be achieved, allowing trial duration to be individualized.

Building on these advances, we propose an integrated framework that combines three complementary approaches: (1) modeling both phases of the oxygen-uptake response, (2) incorporating individualized kinetic information, and (3) using estimation uncertainty to guide testing duration. The first component builds on our previously developed dual-exponential limited-growth Bayesian model for characterizing oxygen-uptake kinetics during walking [16]. This model separately represents the Phase I and Phase II responses, allowing both components of the oxygen-uptake trajectory to contribute to the steady-state estimate. The second component uses an initial calibration trial to provide individualized estimates of the kinetic time constants (τ_1_ and τ_2_), which can then be incorporated as informative priors when estimating steady-state V̇O_2_ during subsequent assessments. Finally, the third component uses posterior uncertainty from the Bayesian model to guide individualized testing duration, identifying when sufficient data have likely been collected to achieve acceptable steady-state V̇O_2_ estimation performance.

The purpose of this study was to investigate whether calibration-informed Bayesian estimation, combined with uncertainty-based stopping criteria, could reduce the metabolic data required to accurately estimate steady-state walking V̇O_2_. Using simulated breath-by-breath data, we evaluated the potential for this approach to minimize testing duration while achieving a prespecified level of estimation accuracy.

## 2. Methods

### 2.1 Study Overview

To address the study objective, we considered two complementary questions. First, can calibration-informed Bayesian estimation reduce the amount of metabolic data required to accurately estimate steady-state walking V̇O_2_ (SS_w_)? Second, can posterior uncertainty identify when sufficient data have been collected to achieve acceptable estimation accuracy?

We used a simulation-based approach to address these questions because the true steady-state oxygen-uptake value is generally unknown during shortened experimental trials. By generating synthetic breath-by-breath data with realistic, but known underlying parameters, we could directly quantify estimation error at every testing duration and establish a retrospective benchmark for when acceptable model estimation accuracy was achieved. This also allowed us to evaluate whether posterior uncertainty could serve as a practical alternative to knowing the true steady-state value when determining when to stop a trial.

For each of 100 simulated individuals, we generated paired synthetic breath-by-breath calibration and evaluation trials, each consisting of an initial resting period followed by walking, consistent with a typical metabolic testing protocol. The purpose of the calibration trial was to characterize an individual’s oxygen-uptake kinetics, which could then be used to improve steady-state estimation during a subsequent evaluation trial. These data were generated using a previously developed dual-exponential model of the oxygen-uptake response, incorporating physiologically plausible parameter distributions and measurement variability [16]. The paired trials for each simulated individual shared individual-specific oxygen-uptake time constants (τ_1_ and τ_2_) but had different resting (SS_r_) and walking (SS_w_) steady-state values, representing repeated testing of the same individual under different walking conditions.

Calibration-derived estimates of τ_1_ and τ_2_ were incorporated as informative priors during subsequent evaluation trials. As illustrated by prior predictive simulations (Fig 1A), more informative and precise time-constant priors constrain the range of plausible oxygen-uptake responses, potentially improving steady-state estimation when limited evaluation data are available. In parallel, the Bayesian model provides a posterior credible interval for SS_w_, whose width reflects uncertainty in the steady-state estimate. As additional evaluation data are collected, this interval generally narrows (Fig 1B), potentially providing a way to determine when sufficient data have been collected. We first evaluated how calibration affected estimation accuracy and the minimum duration required to achieve acceptable accuracy based on the known true SS_w_. We then assessed whether posterior credible interval width could identify comparable stopping durations without requiring knowledge of the true SS_w_.

**Fig 1.**
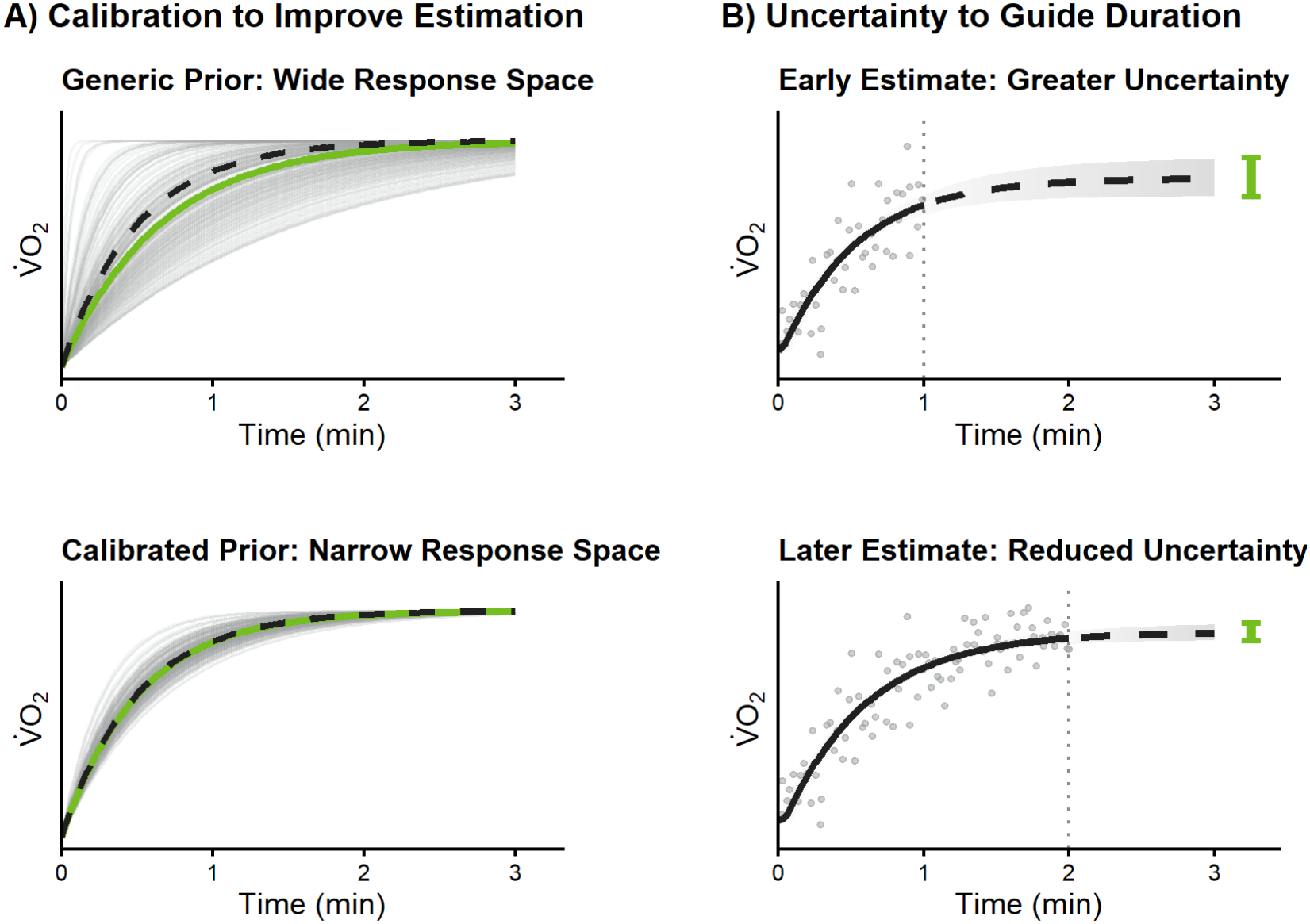
Conceptual illustration of how calibration-informed priors could improve steady-state estimation and posterior uncertainty could be used to guide testing duration. A) Prior predictive simulations demonstrate how generic and calibration-informed τ priors produce wide and narrow ranges of plausible oxygen-uptake responses (gray lines), respectively. Green lines represent median modeled responses, and dashed black lines indicate the true response. B) Example data from a single simulated participant illustrate how increasing the amount of observed data (gray points) reduces uncertainty in steady-state oxygen-uptake estimates. Solid black lines represent fitted responses, dashed black lines represent extrapolated responses, and gray shaded regions indicate 95% credible intervals for the modeled mean response. Green bars indicate the 95% posterior credible intervals for steady-state oxygen uptake, with their widths representing estimation uncertainty. Simplified single-exponential models were used for illustration.

### 2.2 Simulated metabolic data

For each simulated individual, we generated paired calibration and evaluation trials consisting of approximately 3 minutes of rest followed by 5 minutes of walking (Fig 2). The underlying oxygen-uptake response was generated using a dual-exponential limited-growth model that separately represents the initial cardiodynamic (Phase I) and slower primary metabolic (Phase II) responses [16]:

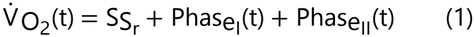

**Fig 2.**
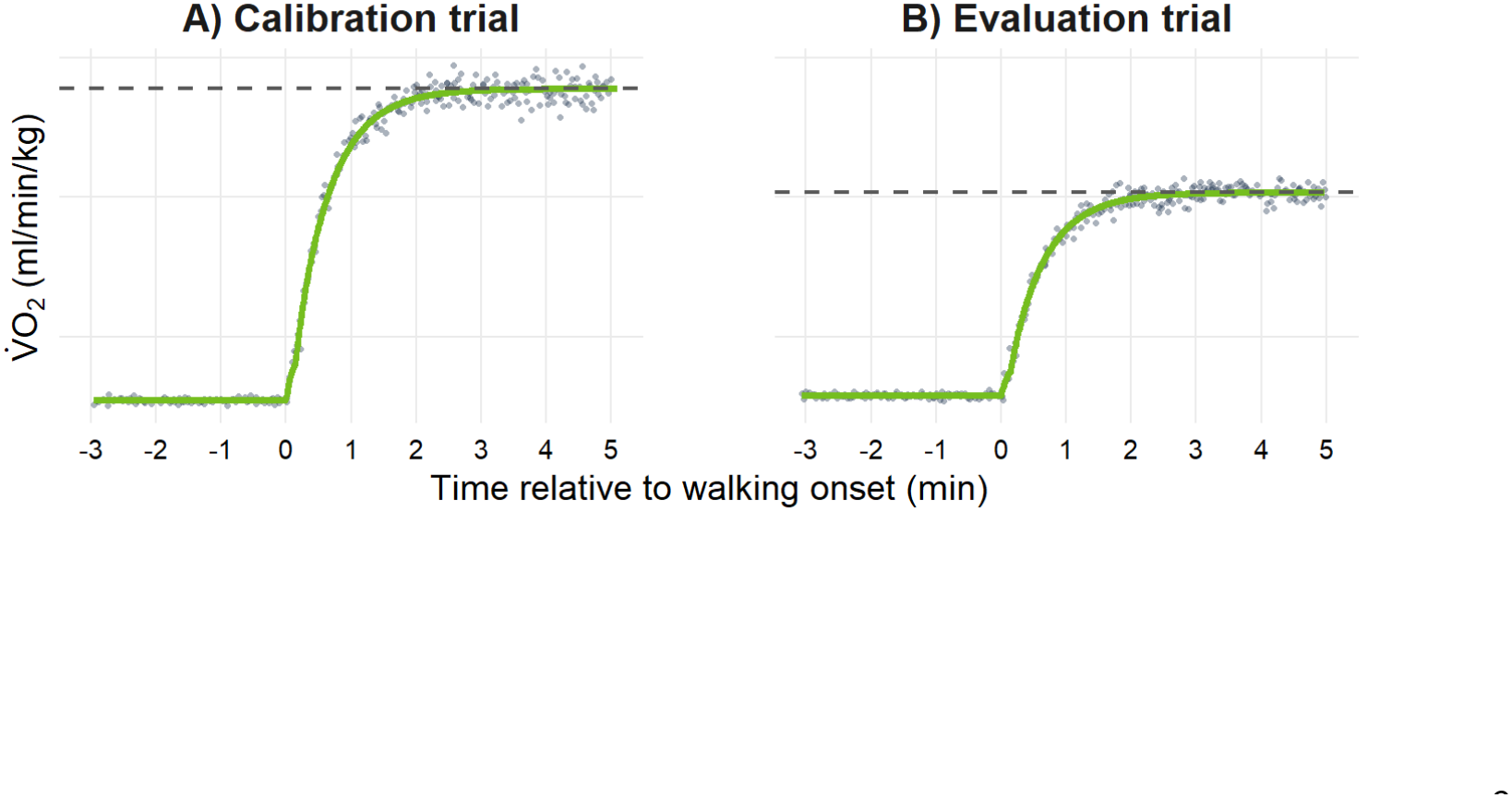
Example of paired simulated calibration (A) and evaluation (B) trials for one individual. Points represent simulated breath-by-breath oxygen-uptake measurements incorporating breath-timing variability and measurement noise. Solid lines represent the underlying noise-free dual-exponential responses, and horizontal dashed lines indicate the true steady-state walking oxygen uptake for each trial. Walking onset occurs at time zero, following approximately 3 minutes of rest and preceding 5 minutes of walking.

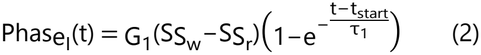

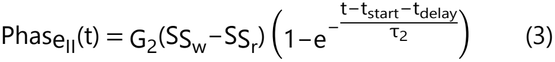

Here, SS_r_ and SS_w_ represent resting and walking steady-state V̇O_2_, respectively; τ_1_ and τ_2_ are the corresponding time constants; G_1_ and G_2_ represent the relative contributions of each phase, constrained such that G_1_ + G_2_ = 1; and t_start_ and t_delay_ describe walking onset and the additional delay before the Phase II response begins. The Phase I and Phase II contributions were defined as zero before their respective onset times (t_start_ and t_start_ + t_delay_), with oxygen uptake remaining at SS_r_ before walking onset.

Model parameters were sampled from physiologically plausible distributions, as detailed in Table 2. For each simulated individual, the sampled oxygen-uptake time constants (τ_1_ and τ_2_), relative contributions of the Phase I and Phase II responses, Phase II delay, breathing characteristics, and measurement-noise magnitude were shared between calibration and evaluation trials. Walking onset (t_start_), resting steady-state oxygen uptake (SS_r_), and walking steady-state oxygen uptake (SS_w_) were independently sampled for each trial. Although breathing characteristics and measurement-noise magnitude were shared, individual breath timestamps and per breath sampling errors were generated independently for each individual trial.

**Table 1.** Comparison of the retrospective true-error benchmark and two CIW-based stopping rules across all calibration conditions.

| **Measure** | **True-error benchmark** | **First crossing** | **Two consecutive** |
|---|---|---|---|
| Reached stopping criterion | 600/600 (100.0%) | 590/600 (98.3%) | 587/600 (97.8%) |
| Evaluation duration, median (IQR), s | 70 (40–110) | 100 (70–150) | 110 (80–160) |
| Additional duration, median (IQR), s | Reference | 30 (10–50) | 40 (20–60) |
| Accurate estimates at stopping | 100% | 569/590 (96.4%) | 578/587 (98.5%) |
| Premature stopping | Not applicable | 21/590 (3.6%) | 9/587 (1.5%) |

**Table 2.** Parameters used to generate simulated breath-by-breath metabolic data.

| **Parameter** | **Units** | **Distribution** | **Shared between trials** | **Notes** |
|---|---|---|---|---|
| τ<sub>1</sub> | s | runif(min = 3, max = 10) | Yes | Phase I time constant |
| τ<sub>2</sub> | s | truncnorm::rtruncnorm(mean = 35.3, sd = 16, a = 10) | Yes | Phase II time constant |
| SS<sub>r</sub> | ml·min<sup>−1</sup>·kg<sup>−1</sup> | rnorm(mean = 6, sd = 1) | No | Resting steady-state V̇O<sub>2</sub> |
| SS𝓌 | ml·min<sup>−1</sup>·kg<sup>−1</sup> | truncnorm::rtruncnorm(mean = 20, sd = 5, a = 8) | No | Walking steady-state V̇O<sub>2</sub> |
| t<sub>start</sub> | s | fGarch::rsnorm(mean = 180, sd = 5, xi = 5) | No | Rest-to-walking transition time |
| t_delay | s | runif(min = 8, max = 24) | Yes | Delay before Phase II response |
| G<sub>1</sub> | Dimensionless | abs(rnorm(mean = 0.2, sd = 0.075)) | Yes | Relative Phase I contribution |
| G<sub>2</sub> | Dimensionless | 1 − G<sub>1</sub> | Yes | Relative Phase II contribution |
| Resting breathing frequency (BR<sub>r</sub>) | breaths/min | truncnorm::rtruncnorm(mean = 25, sd = 5, a = 6) | Yes | Resting breathing rate |
| Walking breathing frequency (BR𝓌) | breaths/min | BR<sub>r</sub> + truncnorm::rtruncnorm(mean = 8, sd = 3, a = 2) | Yes | Walking breathing rate, defined relative to resting breathing rate |
| Resting breathing variability | s | fGarch::rsstd(mean = 1.1, sd = 0.5, nu = 5, xi = 5) | Yes | Variability in resting breath timing |
| Walking breathing variability | s | fGarch::rsstd(mean = 0.6, sd = 0.2, nu = 5, xi = 5) | Yes | Variability in walking breath timing |
| Breath noise factor (\$BNF\$) | Dimensionless | abs(rnorm(mean = 0.09, sd = 0.06)) | Yes | Individual-specific noise magnitude shared across trials |
| Per-breath noise | ml·min<sup>−1</sup>·kg<sup>−1</sup> | rnorm(mean = 0, sd = BNF × SS𝓌) | No | Added breath-level measurement noise |

Complete parameter distributions and details of the breath-by-breath simulation procedure are provided in the Supplementary Material.

### 2.3 Calibration-informed Bayesian estimation

We used Bayesian inference to estimate the dual-exponential model parameters used to generate the simulated breath-by-breath data. Generic prior distributions were specified based on physiological plausibility and existing knowledge of oxygen-uptake kinetics which were independent of the distributions used to generate the simulated data (Supplementary Material). The true parameter values used during simulation were not provided during model estimation.

For each individual, the model was first fit to the complete resting portion of the calibration trial combined with progressively longer portions of walking data, ranging from 1 to 5 minutes in 1-minute increments. The resulting posterior means and standard deviations for τ_1_ and τ_2_ were used to define individualized normal prior distributions for the corresponding evaluation-trial models, with time constants constrained to physiologically plausible positive values (Fig 1). Rather than fixing the time constants at their calibration-derived estimates, this approach incorporated individualized information about oxygen-uptake kinetics while allowing the evaluation-trial data to update those estimates and account for uncertainty in the calibration results. All other model parameters retained their generic priors. A no-calibration condition, using generic priors for all parameters, was included for comparison.

For each model fit, the posterior mean of SS_w_ was used as the steady-state estimate, and the width of its posterior 95% credible interval was used to quantify estimation uncertainty. Bayesian models were implemented using *rstan* in *R*, with convergence assessed using the potential scale reduction statistic (R̂), effective sample size, and divergent transitions.

### 2.4 Evaluation of shortened walking trials

To evaluate the effects of calibration and evaluation duration on SS_w_ estimation, we fit the Bayesian model to the complete resting portion of each evaluation trial combined with progressively longer portions of walking data, ranging from 30 to 300 seconds in 10-second increments. This simulated the accumulation of metabolic data during an ongoing walking trial. Each evaluation duration was analyzed using priors derived from calibration trials of varying durations (0–5 minutes), producing 6 calibration durations × 28 evaluation durations.

Calibration performance was assessed using the absolute error of the posterior mean estimates of τ_1_ and τ_2_ relative to their known true values, and the width of their posterior 95% credible intervals as a measure of precision. For the no-calibration condition, precision was represented by the nominal 95% interval width of the corresponding generic normal prior distributions. Evaluation-trial performance was assessed using signed and absolute SS_w_ estimation errors.

We selected an acceptable absolute error threshold of 1.5 ml·min^−1^·kg^−1^, corresponding to approximately 7.5% of the mean simulated SS_w_ and consistent with previously reported minimum detectable changes of approximately 7–10% during submaximal walking [20]. This threshold represented a practical performance criterion rather than a definitive physiological cutoff.

To establish a retrospective benchmark for the evaluation duration required to achieve acceptable accuracy, we identified the earliest duration at which each individual’s absolute SS_w_ error fell below the prespecified threshold and remained below that threshold for all subsequent evaluated durations (*sustained-threshold criterion*). Requiring sustained accuracy prevented transient crossings of the threshold from being erroneously interpreted as stable estimation accuracy. Because this benchmark required knowledge of the true SS_w_ and all subsequent estimates, it could only be evaluated retrospectively and was not intended as a prospective stopping rule.

### 2.5 Uncertainty-based stopping criterion

Because the true SS_w_ is unknown during actual metabolic testing, we evaluated whether posterior uncertainty could be used to identify when sufficient evaluation data had been collected to achieve acceptable estimation accuracy. Uncertainty was quantified using the width of the posterior 95% credible interval (CIW) for SS_w_:

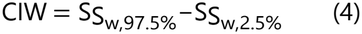

Because CIW does not directly represent the absolute error of the estimated SS_w_, we used the simulated data to establish an empirical relationship between these quantities. We first assessed their association using Pearson correlation, then fit a 95th-percentile quantile regression to estimate the conditional 95th percentile of absolute error as a function of CIW:

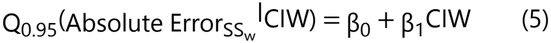

We used the fitted relationship to identify the CIW threshold (δ_CIW_) corresponding to our prespecified acceptable absolute error (δ) of 1.5 ml·min^−1^·kg^−1^:

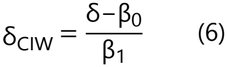

This calibrated threshold was intended to identify a level of posterior uncertainty below which approximately 95% of estimates would be expected to meet the acceptable-error criterion, based on the empirical relationship observed in the simulated data.

#### Evaluating the stopping criterion

We evaluated two stopping rules designed for prospective implementation as metabolic data accumulated. The *first-crossing criterion* identified the earliest evaluation duration at which CIW fell below δ_CIW_, representing the earliest opportunity to stop testing. However, because CIW may fluctuate as additional data are collected, a single threshold crossing could lead to premature stopping. We therefore also evaluated a *two-consecutive criterion*, which required CIW to remain below the threshold for two consecutive evaluated durations (10 seconds apart), with stopping occurring at the second observation.

To assess the performance of each rule, we calculated the proportion of evaluation trials that reached the stopping criterion, the evaluation duration required to stop, and the proportion of estimates meeting the acceptable-error threshold at stopping. Premature stopping was defined as satisfying the CIW criterion despite the true absolute SS_w_ error exceeding the acceptable threshold. Performance was summarized across 600 individual–calibration combinations (100 individuals × 6 calibration durations), with repeated observations from the same individual treated as related rather than independent observations.

To evaluate whether the uncertainty-based stopping criterion generalized beyond the data used to establish the CIW threshold, we performed participant-level five-fold cross-validation. Individuals were divided into five groups of 20, with all observations from each individual retained within the same fold. In each iteration, the quantile regression was fit using 80 individuals, and the resulting CIW threshold was evaluated using the remaining 20 individuals. Stopping-rule performance was summarized across the held-out observations.

A retrospective sustained-CIW stopping criterion was additionally evaluated as a supplementary sensitivity analysis (Supplementary Material). Unlike the first-crossing and two-consecutive rules, this criterion required knowledge of all subsequent evaluation durations and was therefore unsuitable for prospective implementation.

### 2.6 Statistical Analysis

Unless otherwise specified, results are reported as median (interquartile range [IQR]), with the IQR presented in parentheses. The relationship between estimated and true SS_w_ values was characterized using the squared Pearson correlation coefficient (r^2^), mean signed bias, and 95% limits of agreement (mean signed error ± 1.96 standard deviations).

Selected comparisons of estimation performance were evaluated using within-individual paired differences, summarized by medians and IQRs. Percentile-based 95% confidence intervals were estimated using 10,000 bootstrap resamples, with resampling performed at the simulated-individual level to account for repeated measurements across calibration and evaluation conditions [21]. Paired comparisons of stopping durations were restricted to individual–calibration combinations that reached both stopping criteria, with stopping proportions reported separately.

Posterior 95% credible interval coverage was calculated as the proportion of model fits in which the true SS_w_ fell within the corresponding interval. Coverage was evaluated separately from stopping-rule accuracy to distinguish the calibration of posterior uncertainty from the accuracy of point estimates drawn from the posterior.

All simulations and statistical analyses were performed using *R* version 4.5.1.

## 3. Results

### 3.1 Calibration improved priors for oxygen-uptake kinetics

Increasing calibration-trial duration improved the precision of τ_2_ estimates, with smaller improvements in τ_2_ accuracy (Fig 3). Median (IQR) τ_2_ precision, quantified as the width of the posterior 95% credible interval, improved from 98.0 (98.0–98.0) seconds without calibration, where precision was defined by the fixed generic prior distribution, to 21.3 (11.4–43.4) seconds after 3 minutes of calibration and 17.2 (9.5–30.9) seconds after 5 minutes. The greatest improvement occurred within the first 3 minutes, with smaller gains observed at longer calibration durations.

**Fig 3.**
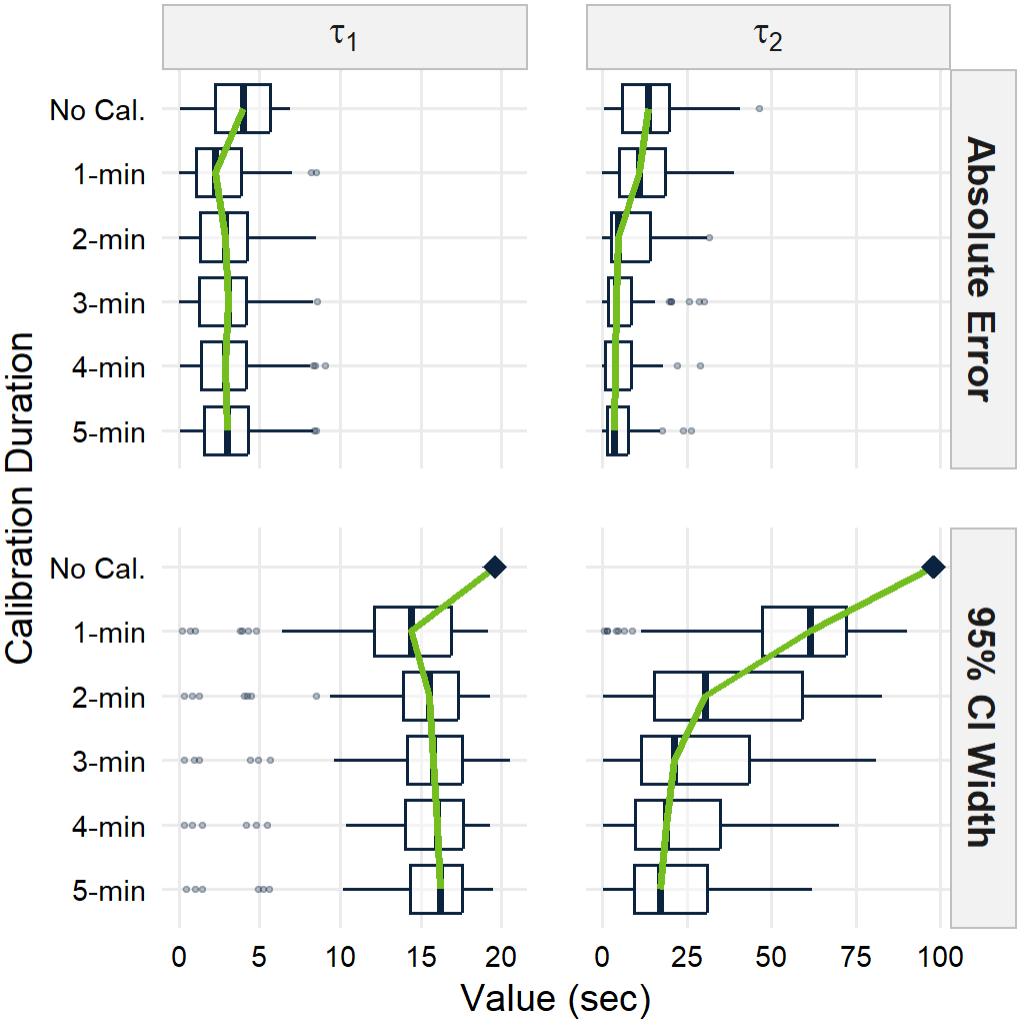
Accuracy and precision of τ_1_ and τ_2_ estimates across calibration durations. Absolute error represents the difference between the posterior mean and true parameter value. Precision is represented by the width of the posterior 95% credible interval. For the no-calibration condition, diamonds represent the fixed 95% interval widths of the generic priors rather than posterior estimates. Boxplots show distributions across simulated individuals, and green lines connect median values. Lower values indicate better accuracy and precision.

Calibration also improved the accuracy of τ_2_ estimates, although the changes were less pronounced. Absolute estimation error decreased from 13.7 (5.7–19.9) seconds without calibration to 4.2 (1.7–8.6) seconds after 3 minutes and 3.5 (1.3–7.6) seconds after 5 minutes. In contrast, estimates of the faster τ_1_ showed smaller and less consistent improvements in precision and accuracy with increasing calibration duration.

Overall, these results indicate that relatively short calibration trials provided useful, individualized information about oxygen-uptake kinetics, particularly by reducing uncertainty in the slower Phase II response represented by τ_2_.

### 3.2 Calibration-informed priors reduced steady-state estimation error from shortened evaluation trials

Absolute SS_w_ estimation error generally decreased with increasing evaluation-trial duration across all calibration conditions (Fig 4). However, models using individualized τ_1_ and τ_2_ priors derived from longer calibration trials generally achieved lower estimation errors than those using shorter calibration trials or generic priors without calibration.

**Fig 4.**
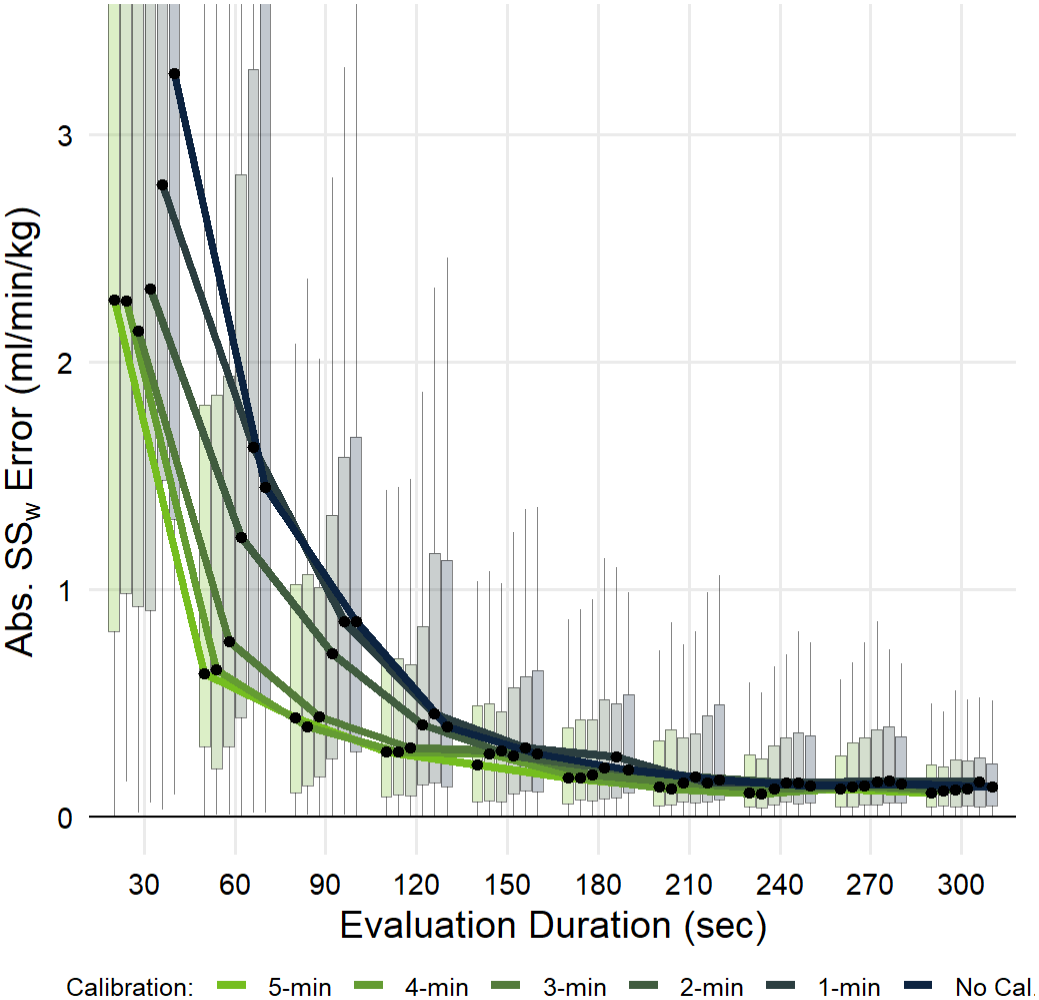
Absolute SS_w_ error across calibration-trial and evaluation-trial durations. Boxplots show absolute error distributions across simulated individuals, with outlier points omitted for visual clarity. Lines connect median values within each calibration condition.

The benefit of calibration was most pronounced for evaluation trials lasting approximately 60–120 seconds, when oxygen uptake was still changing rapidly. For example, after 90 seconds of evaluation, absolute SS_w_ error was 0.39 (0.14–1.06) ml·min^−1^·kg^−1^ with 4 minutes of calibration, compared with 0.86 (0.28–1.67) ml·min^−1^·kg^−1^ without calibration. The median paired reduction in absolute error was 0.21 ml·min^−1^·kg^−1^, with calibration improving estimation accuracy in 68% of simulated individuals, demonstrating the potential for individualized calibration to improve estimation performance from shorter evaluation trials. Most of the improvement was achieved with 3–4 minutes of calibration, with relatively little additional benefit from extending calibration to 5 minutes.

Overall, these findings indicate that individualized kinetic priors derived from calibration trials improved SS_w_ estimation from shortened walking trials, with the greatest benefit occurring during the early portion of the oxygen-uptake response.

### 3.3 Required evaluation duration based on true estimation error

Using the known true SS_w_ as a best-case benchmark, the evaluation duration required to achieve and maintain an absolute estimation error below 1.5 ml·min^−1^·kg^−1^ decreased with increasing calibration duration (Fig 5A). Without calibration, the required evaluation duration was 85 sec (60– 120), compared with 60 sec (38–90) following a 3-minute calibration trial. Required duration decreased further to 50 sec (40–92) with 4 minutes of calibration and 50 sec (40–92) with 5 minutes of calibration.

**Fig 5.**
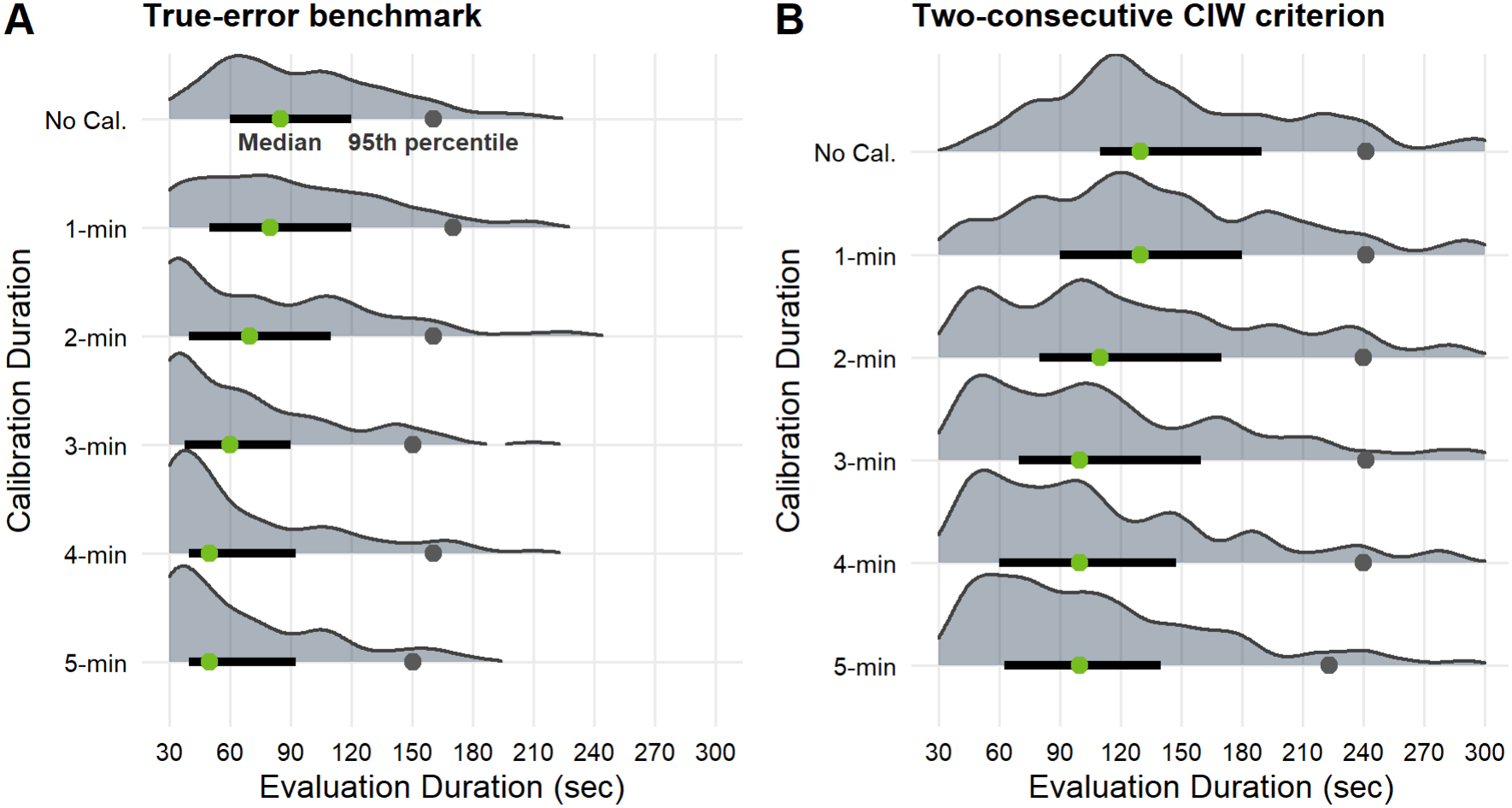
Evaluation-trial duration required to satisfy two stopping criteria applied to the same underlying steady-state oxygen-uptake estimates. (A) Required duration based on known true SS_w_ estimation error, using a retrospective sustained-accuracy criterion. (B) Required duration based on two consecutive observations below the empirically calibrated posterior credible interval width (CIW) threshold, using uncertainty as a surrogate for acceptable estimation accuracy. Green points indicate medians, black bars represent interquartile ranges, and dark gray points indicate the 95th percentile.

The largest reduction in required evaluation duration occurred between the no-calibration and 3-minute calibration conditions. The median paired reduction was 20 seconds (95% bootstrap CI: 10–30 seconds), with calibration reducing required duration in 74% of simulated individuals. Additional calibration beyond 3 minutes produced smaller improvements in median required duration but continued to reduce the upper end of the duration distribution for some individuals.

These findings establish a retrospective, best-case benchmark for the evaluation duration required to achieve acceptable SS_w_ estimation accuracy under each calibration condition.

### 3.4 Relationship between posterior uncertainty and estimation error

Posterior credible interval width (CIW) was positively associated with true absolute SS_w_ estimation error (r = 0.75), with larger CIW values generally corresponding to greater estimation error (Fig 6). This relationship suggests that posterior uncertainty may provide useful information about estimation accuracy.

**Fig 6.**
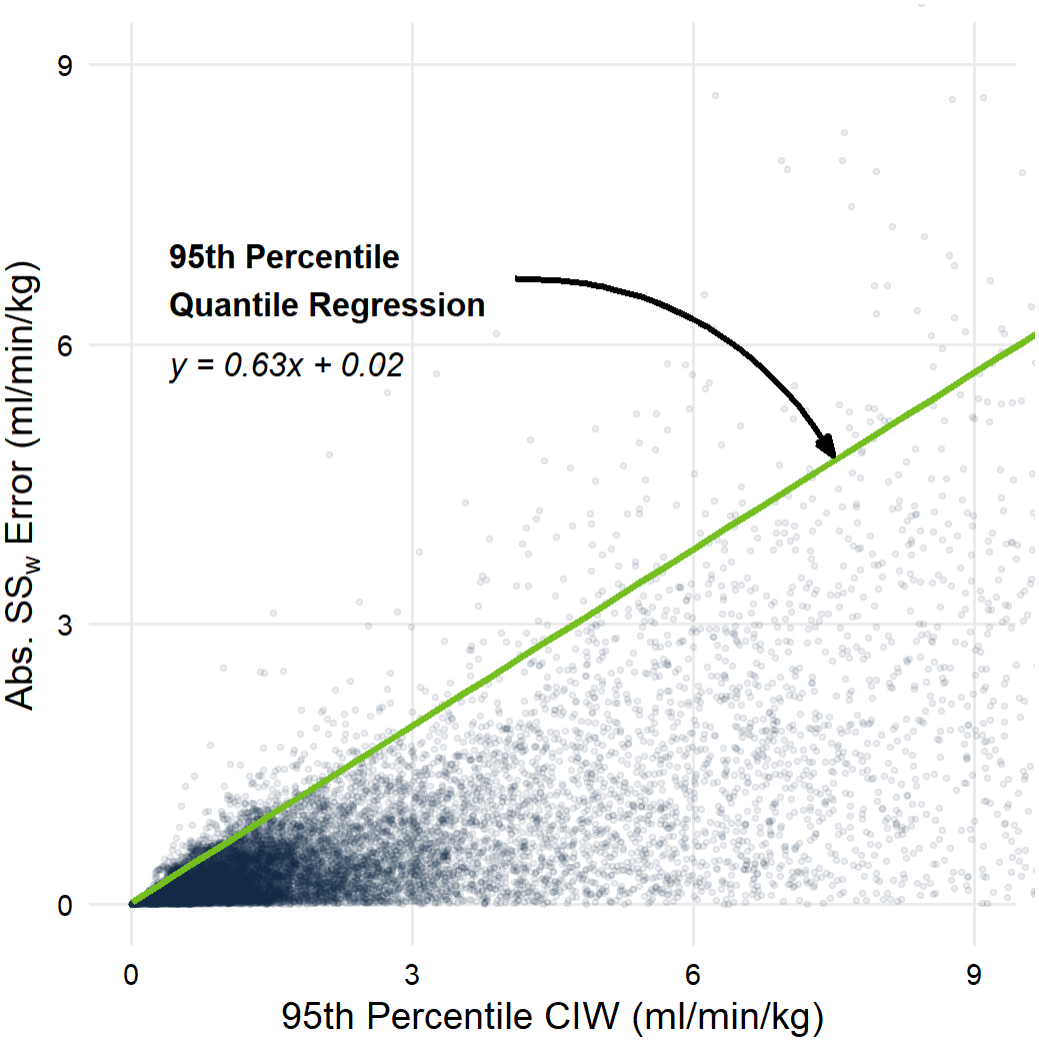
Relationship between posterior credible interval width and absolute steady-state error. The colored line represents the 95th-percentile quantile regression used to derive the uncertainty-based stopping threshold.

The 95th-percentile quantile regression established an empirical relationship between CIW and the upper portion of the absolute estimation-error distribution. Based on this relationship, the prespecified acceptable absolute error of 1.5 ml·min^−1^·kg^−1^ corresponded to a calibrated CIW threshold of 2.3 ml·min^−1^·kg^−1^. This was greater than the unadjusted CIW threshold of 1.5 ml·min^−1^·kg^−1^, indicating that directly equating interval width with acceptable estimation error would impose a more restrictive stopping criterion than suggested by the fitted relationship.

The calibrated CIW threshold was subsequently used to evaluate whether posterior uncertainty could identify when sufficient metabolic data had been collected to achieve acceptable SS_w_ estimation accuracy.

### 3.5 Testing duration and accuracy using CIW-based stopping

Using the regression-adjusted CIW threshold of 2.3 ml·min^−1^·kg^−1^, 590 of 600 (98.3%) simulated individual–calibration combinations reached the first-crossing criterion, while 587 of 600 (97.8%) reached the two-consecutive criterion within the full 5-minute (300-second) evaluation period. Under the first-crossing criterion, the required evaluation duration was 100 (70–150) seconds, with 569 of 590 (96.4%) estimates meeting the absolute-error threshold of 1.5 ml·min^−1^·kg^−1^ at stopping.

Requiring two consecutive observations below the CIW threshold increased the median evaluation duration to 110 (80–160) seconds but improved estimation accuracy at stopping. The number of premature stopping decisions decreased from 21 (3.6%) with the first-crossing criterion to 9 (1.5%) with the two-consecutive criterion, with 578 of 587 (98.5%) estimates meeting the acceptable-error threshold. The median additional evaluation time relative to first crossing was 10 seconds.

Evaluation duration under the two-consecutive criterion generally decreased with increasing calibration duration (Fig 5B). Required trial duration decreased from 130 sec (110–190) without calibration to 100 sec (70–160) following 3 minutes of calibration and 100 sec (60–148) following 4 minutes. Extending calibration to 5 minutes provided little additional reduction (100 sec (62– 140)). Following 4 minutes of calibration, 26% of evaluations satisfied the two-consecutive stopping criterion within 60 seconds, compared with 4% without calibration. All estimates stopping within 60 seconds in these two conditions met the prespecified accuracy threshold.

Importantly, the true-error benchmark and uncertainty-based stopping criteria were applied to the same underlying model estimates. The retrospective benchmark demonstrated that the Bayesian model often achieved acceptable estimation accuracy substantially earlier than the uncertainty-based stopping criteria indicated. The distinction was how acceptable accuracy was identified: the retrospective benchmark used knowledge of the true SS_w_, whereas uncertainty-based stopping relied on credible interval width as a surrogate for estimation accuracy. Thus, the additional testing time required by uncertainty-based stopping did not reflect slower convergence of the underlying model estimates, but rather the challenge of determining when those estimates were sufficiently accurate without knowing the true steady-state value.

Compared with the retrospective true-error benchmark, the first-crossing criterion required a median of 30 additional seconds (IQR: 10–50), while the two-consecutive criterion required 40 additional seconds (IQR: 20–60) (Table 1; Fig 5).

Five-fold cross-validation demonstrated that the calibrated CIW threshold and stopping performance were consistent across simulated individuals. Cross-validated estimation accuracy at stopping was 96.6% with first crossing and 98.5% with two consecutive observations, compared with 96.4% and 98.5%, respectively, in the original analyses. Required evaluation durations were 100 (70–150) seconds and 110 (80–160) seconds, respectively, closely matching the original results.

Overall, these findings indicate that requiring two consecutive observations below the calibrated CIW threshold substantially reduced premature stopping with a relatively small increase in evaluation duration. This approach maintained high estimation accuracy while allowing evaluation duration to vary across individuals and calibration conditions.

### 3.6 Accuracy and agreement at the two-consecutive CIW stopping point

Among the 587 simulated individual–calibration combinations reaching the two-consecutive stopping criterion, 578 of 587 (98.5%) SS_w_ estimates fell within the acceptable-error threshold of ±1.5 ml·min^−1^·kg^−1^ at stopping (Fig 7A).

**Fig 7.**
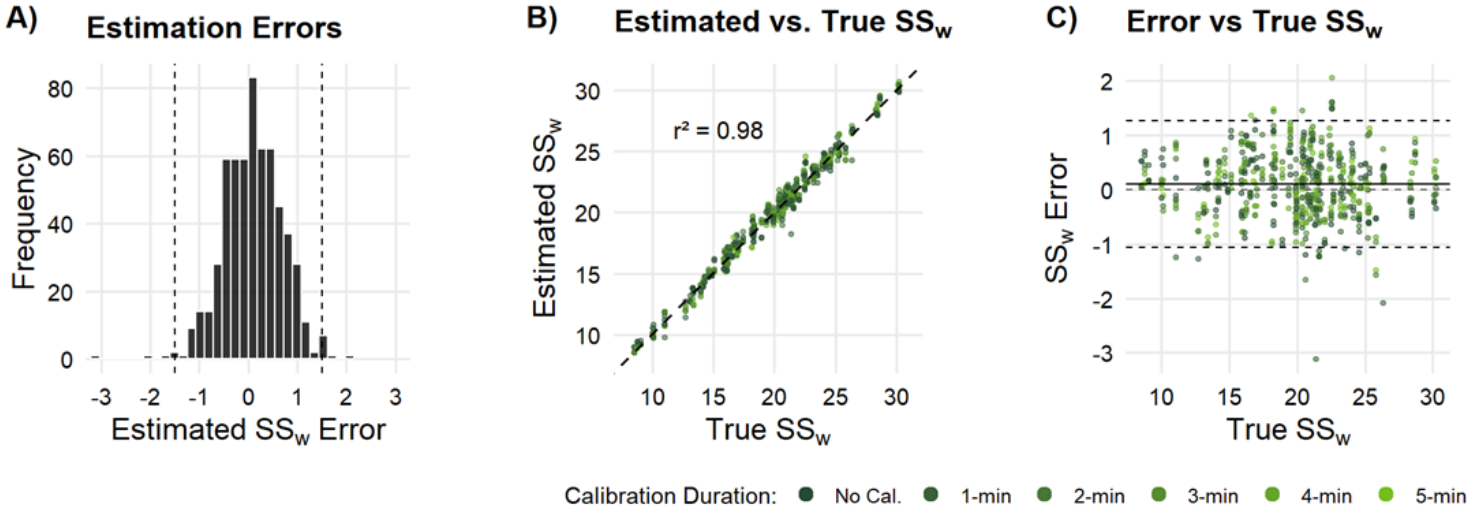
Estimation performance at the two-consecutive CIW stopping criterion across all calibration conditions. (A) Distribution of signed steady-state oxygen-uptake estimation errors, with dashed lines indicating the prespecified acceptable-error thresholds (±1.5 ml/min/kg). (B) Estimated versus true steady-state oxygen uptake, with the dashed line representing perfect agreement. (C) Signed estimation error versus true steady-state oxygen uptake, with the solid horizontal line indicating mean bias and dashed lines indicating the 95% limits of agreement. Point colors *indicate calibration duration. All oxygen-uptake values and errors are expressed in ml·min^−1^·kg^−1^*.

Estimated and true SS_w_ values were strongly correlated (r = 0.99), with a mean absolute estimation error of 0.48 ml·min^−1^·kg^−1^ and a root mean squared error of 0.60 ml·min^−1^·kg^−1^ (Fig 7B). Signed estimation errors showed little systematic bias, with a mean difference of 0.10 ml·min^−1^·kg^−1^ and 95% limits of agreement ranging from -1.07 to 1.27 ml·min^−1^·kg^−1^ (Fig 7C).

### 3.7 Credible interval coverage

Overall, the posterior 95% credible intervals contained the true SS_w_ in 85% of model fits. Coverage did not change when the analysis was restricted to fits with CIW less than or equal to 3 ml·min^−1^·kg^−1^ (84.6%), indicating that undercoverage was not limited to estimates with relatively wide posterior intervals.

These findings indicate that the posterior credible intervals exhibited lower than nominal 95% coverage, even among estimates with relatively narrow intervals. However, credible interval coverage and the ability of CIW to identify sufficiently accurate point estimates represent distinct measures of model performance. The latter was the primary intended application of posterior uncertainty in this study.

## 4. Discussion

Using simulated breath-by-breath metabolic data, we found that individualized calibration of oxygen-uptake kinetics improved steady-state walking V̇O_2_ (SS_w_) estimation from shortened trials. The greatest benefit arose from improved estimation of the slower Phase II response, with most improvements achieved after approximately 3 -4 minutes of calibration. We also demonstrated that posterior uncertainty could be empirically related to estimation error to establish individualized stopping criteria, with the two-consecutive criterion providing accurate estimates while substantially reducing evaluation duration relative to conventional steady-state testing. Together, these findings support the potential for combining calibration-informed Bayesian estimation with uncertainty-based stopping to reduce metabolic testing requirements.

### 4.1 Value of calibration-informed estimation

The primary benefit of calibration was improved estimation of τ_2_. When only the early portion of a walking trial is available, the model must extrapolate the transient oxygen-uptake response to estimate its eventual steady-state value. More accurate and precise individualized τ_2_ priors help constrain this extrapolation, reducing uncertainty in the steady-state estimate.

In contrast, calibration produced smaller and less consistent improvements in τ_1_, suggesting that characterization of the slower Phase II response was particularly important for estimating SS_w_ from shortened trials. Because the Phase I response occurs relatively rapidly, uncertainty in τ_1_ may have less influence on extrapolation to steady state. Nevertheless, representing both phases allows the model to characterize the complete oxygen-uptake response.

Although calibration requires an initial investment in testing time, the resulting kinetic information (and subsequent benefit) can be applied to subsequent walking conditions. Consequently, individualized calibration is most beneficial in protocols involving repeated metabolic assessments rather than a single walking condition.

### 4.2 Posterior uncertainty as a stopping criterion

Previous approaches have demonstrated that transient metabolic measurements can be used to estimate steady-state energetic cost without waiting for the physiological response to stabilize [9–11]. However, these approaches have generally relied on predetermined evaluation durations. An important distinction of the present approach is the ability to adapt testing duration to the uncertainty associated with each individual steady-state estimate, potentially allowing testing to stop earlier when sufficient information has been collected while extending measurements when uncertainty remains high.

For example, Zhang et al. [9] used fixed 120-second evaluation periods to estimate metabolic cost during human-in-the-loop optimization. In contrast, our uncertainty-based approach adjusts evaluation duration based on uncertainty in the model’s estimate rather than relying on a predetermined testing duration. With 4 minutes of calibration, 63.3% of evaluations satisfied the stopping criterion in less than 120 seconds, compared with 33.7% without calibration. Although these results are not a direct comparison of estimation accuracy between methods, they illustrate the potential advantage of using uncertainty to determine when sufficient data have been collected, rather than assuming a fixed duration will provide acceptable estimation performance for everyone.

Importantly, CIW does not directly represent estimation error. By empirically relating posterior uncertainty to known estimation error using 95th-percentile quantile regression, we established a CIW threshold corresponding to our prespecified acceptable-error criterion. The first-crossing stopping rule resulted in 96.4% of estimates meeting this criterion, closely matching the approximately 95% accuracy targeted by the calibration procedure. Although this agreement does not guarantee 95% accuracy in future applications, it suggests that the empirical calibration performed as intended within the simulated data.

Requiring two consecutive CIW observations below the threshold improved accuracy to 98.5% and reduced premature stopping from 3.6% to 1.5%, while increasing the median evaluation duration by only 10 seconds. Similar performance was observed during participant-level cross-validation, with 98.5% of estimates meeting the acceptable-error criterion in held-out simulated individuals. These findings suggest that requiring consecutive observations provides a practical safeguard against transient reductions in posterior uncertainty with relatively little additional testing time.

An important finding is that the Bayesian model frequently achieved acceptable steady-state estimation accuracy before the uncertainty-based stopping criterion was satisfied (Fig 5). This suggests that further reductions in testing duration may be possible, not necessarily by improving the underlying estimates, but by more efficiently identifying when those estimates are sufficiently accurate. The difference between the retrospective true-error benchmark and uncertainty-based stopping durations therefore highlights an opportunity to improve stopping decisions without necessarily changing the underlying estimation model.

Although posterior 95% credible intervals exhibited lower than nominal coverage, CIW remained informative about point-estimate accuracy. This distinction is important because the stopping criterion was calibrated to predict whether an estimated SS_w_ met a specified absolute-error threshold, rather than whether the true value fell within its posterior credible interval. Nevertheless, the reliability of this relationship must be established using measured metabolic data before the stopping criterion can be applied prospectively.

### 4.3 Implications for repeated-condition metabolic testing

The potential benefit of calibration-informed Bayesian estimation is greatest in protocols involving repeated assessments across multiple walking conditions, such as orthotic tuning, assistive-device evaluation, and human-in-the-loop optimization. Although calibration requires an initial investment in testing time, the resulting individualized kinetic information can be applied to subsequent conditions, potentially reducing total testing duration.

For example, in a 10-condition protocol, conventional testing with 5-minute walking trials would require 50 minutes of walking. Using a 4-minute calibration trial followed by nine shortened evaluations lasting the median two-consecutive CIW stopping duration (100 seconds) would reduce total walking time to approximately 19.0 minutes, representing a 62% reduction. The calibration trial could also provide an SS_w_ estimate for the first condition, although its accuracy was not specifically evaluated as part of the stopping-rule analysis. While this represents a theoretical application of the simulation results rather than an experimentally demonstrated reduction, it illustrates how time savings could accumulate across repeated conditions.

A potential extension of this approach would be to update individualized kinetic priors using information from each successive evaluation trial rather than relying exclusively on an initial calibration trial. This could progressively improve the characterization of individual oxygen-uptake kinetics and potentially reduce the data required for subsequent measurements.

Ultimately, reducing metabolic testing duration could decrease participant fatigue and improve the feasibility of repeated-condition protocols, particularly for individuals with limited walking capacity who may have difficulty completing conventional steady-state trials.

### 4.4 Limitations and Future Directions

Several limitations should be considered when interpreting these findings. First, the study used simulated breath-by-breath metabolic data, allowing estimation accuracy to be evaluated against known true steady-state values. However, simulated data may not fully capture the variability of measured physiological responses. Furthermore, because the data were generated using the same general dual-exponential model structure employed for estimation, performance may be more favorable than when analyzing responses that deviate from the assumed model. Although the true parameter values and their generating distributions were not directly provided during estimation, validation using measured metabolic data remains essential.

Second, calibration and evaluation trials were assumed to share the same underlying oxygen-uptake time constants. In practice, these parameters may vary with walking intensity, fatigue, or other physiological factors, potentially reducing the benefit of individualized calibration. Additionally, individualized priors were constructed using the posterior means and standard deviations of the calibration-derived time constants rather than their complete posterior distributions. Future studies should examine the robustness of calibration to changes in kinetic parameters and whether retaining more complete posterior information improves estimation performance.

Third, although the first-crossing and two-consecutive stopping rules relied only on information available at the time of each decision, their performance was evaluated retrospectively using simulated data. The empirical relationship between CIW and estimation error was initially developed and evaluated using the same simulated dataset. Participant-level five-fold cross-validation demonstrated similar performance in held-out simulated individuals, supporting the stability of the approach within the simulation framework, but does not establish generalizability to measured metabolic responses. The CIW threshold will therefore require validation, and potentially recalibration, using measured data before prospective implementation.

Finally, posterior 95% credible intervals exhibited lower than nominal coverage, indicating that model-derived uncertainty did not fully reflect the observed variability in estimation error. Although CIW remained informative about point-estimate accuracy, the observed undercoverage highlights the importance of empirically validating the relationship between posterior uncertainty and estimation error before using CIW to guide stopping decisions. Practical implementation will also require access to breath-by-breath measurements during testing and sufficiently efficient computational methods to update Bayesian estimates as data accumulate.

Together, these considerations highlight the need to evaluate the method using measured metabolic data, including responses that differ from the assumed kinetic model, and to prospectively validate the stopping criteria before clinical or research implementation.

### 4.5 Conclusion

Individualized calibration of oxygen-uptake kinetics improved steady-state walking V̇O_2_ estimation from shortened trials in simulated breath-by-breath data, particularly through improved characterization of the slower Phase II response. Furthermore, posterior uncertainty could be empirically calibrated against estimation error to establish individualized stopping criteria. Requiring two consecutive observations below the calibrated uncertainty threshold improved stopping accuracy with relatively little additional evaluation time. Together, these findings demonstrate the potential for combining individualized kinetic information with uncertainty-based stopping to reduce metabolic testing duration across repeated walking conditions. Validation using measured metabolic data and prospective evaluation of the stopping criteria are needed before practical implementation.

### 4.6 Funding

This study was supported by the Eunice Kennedy Shriver National Institute of Child Health & Human Development of the National Institutes of Health under award number R21HD104112 (KMS, MHS, AJR). This research was fully financed (100%) with federal funds. The content is solely the responsibility of the authors and does not necessarily represent the official views of the National Institutes of Health.

## 6. Supplementary Material

### 6.1 Simulation of breath-by-breath metabolic data

Paired calibration and evaluation trials were generated for 100 simulated individuals, each representing a transition from rest to walking. The trials shared the same underlying oxygen-uptake time constants (τ_1_ and τ_2_), Phase II delay (t_delay_), relative contributions of the two response phases (G_1_ and G_2_), breathing characteristics, and measurement-noise magnitude. Walking onset (t_start_), resting steady-state oxygen uptake (SS_r_), and walking steady-state oxygen uptake (SS_w_) were generated independently for each trial. This design reflects the intended application in which an individual’s underlying oxygen-uptake kinetics remain relatively consistent across repeated walking conditions, while the timing of the walking transition and steady-state metabolic demands may differ.

The simulated oxygen-uptake response was defined piecewise according to the timing of the rest-to-walking transition and the onset of Phase II. Before walking onset (t < t_start_), oxygen uptake remained at the resting steady-state value (SS_r_). Following walking onset, the Phase I response increased exponentially toward its contribution to the total steady-state change. The Phase II response began after the specified physiological delay (t_delay_), at which point both exponential components contributed to the overall oxygen-uptake trajectory. The relative contributions of the two phases were constrained to sum to one, ensuring that the model approached SS_w_ as time increased.

Simulation parameters were sampled from distributions intended to approximate oxygen-uptake responses observed in individuals with cerebral palsy (Table 2). For each simulated individual, an underlying noise-free oxygen-uptake trajectory was generated for two trials using the dual-exponential model. Resting and walking steady-state values and walking onset times were sampled independently for each trial, while the remaining physiological and variability parameters were shared.

Breath timestamps were generated using separate resting and walking breathing rates, expressed as the corresponding mean intervals between breaths. Normally distributed temporal variability was added independently to individual breath timestamps, using separate variability parameters for resting and walking periods. Breath timing was simulated independently for the calibration and evaluation trials. The resulting breath-level measurement noise had a standard deviation averaging approximately 10% of the corresponding resting or walking steady-state oxygen uptake.

Measurement variability was introduced using an individual-specific noise factor sampled from the distribution described in Table 2. During rest, oxygen-uptake observations were sampled from a truncated normal distribution centered on SS_r_, with a standard deviation proportional to SS_r_.

During Phase I, truncated normally distributed noise was added to the underlying oxygen-uptake response, with its standard deviation proportional to SS_w_. Following Phase II onset, normally distributed noise was added with the same proportional scaling. Measurement errors were generated independently for each breath and trial, despite the shared individual-specific noise factor.

The simulation initially generated approximately 3 minutes of resting and 6 minutes of walking data for each trial. For the present analyses, only the first 5 minutes of walking data were used. Calibration datasets were restricted to 0–300 seconds of walking in 60-second increments, while evaluation datasets were restricted to 30–300 seconds in 10-second increments. All selected datasets retained the preceding resting observations.

### 6.2 Simulation parameter distributions

### 6.3 Generic priors used for Bayesian model fitting

Generic prior distributions were specified for the Bayesian model based on physiological plausibility and prior knowledge of oxygen-uptake kinetics (Table 3). These distributions were used for model estimation and were distinct from the parameter distributions used to generate the simulated metabolic data (Table 2).

**Table 3.**
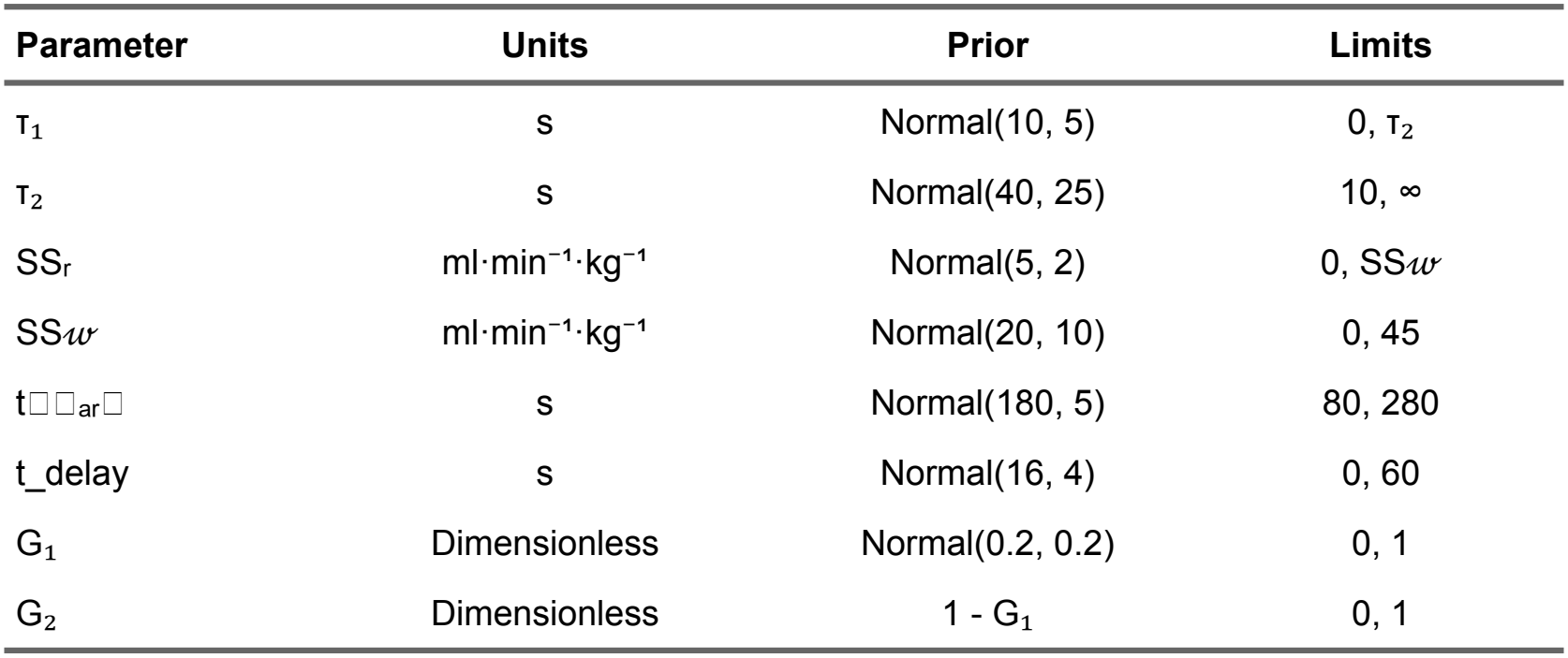
Generic model priors.

### 6.4 Bayesian model implementation

The dual-exponential model was implemented in Stan using a normal likelihood for the observed breath-by-breath oxygen-uptake values:

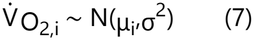

where μ_i_ represents the expected oxygen-uptake response at the time of breath i, calculated using the dual-exponential model, and σ represents the residual standard deviation. A common residual standard deviation was estimated across observations within each model fit, with an exponential prior having a rate parameter of 1.

The model incorporated constraints to maintain physiologically plausible parameter values. Walking steady-state oxygen uptake was restricted to 0–45 ml·min^−1^·kg^−1^, resting steady-state oxygen uptake was constrained between zero and the walking value, τ_2_ was restricted to values greater than 10 seconds, and τ_1_ was constrained between zero and τ_2_. The Phase I gain was restricted to 0–1, walking onset to 80–280 seconds, and the Phase II delay to 0–60 seconds. Generic prior distributions are summarized in Table 3.

The expected oxygen-uptake response was implemented piecewise. Before walking onset, the expected response equaled resting steady-state oxygen uptake. Between walking onset and the beginning of Phase II, only the Phase I component contributed. After the Phase II delay, both exponential components contributed to the total response.

Posterior distributions were estimated using two Markov chains, each with 1,200 iterations, including 600 warmup iterations. Posterior means and standard deviations were extracted for model parameters, while the 2.5th and 97.5th posterior percentiles were used to calculate 95% credible intervals.

Model convergence was assessed using the potential scale reduction statistic (R̂), effective sample size, and the number of divergent transitions. These diagnostics were calculated across all eight estimated model parameters for each fit. Calibration models were fitted once for each simulated individual and calibration duration, with their posterior summaries reused across the corresponding evaluation-trial durations. This avoided redundant calibration fitting without changing the underlying statistical model.

### 6.5 Construction of individualized priors

Calibration-trial posterior distributions were used to construct individualized prior distributions for the evaluation-trial models. For each calibration duration, the posterior mean and standard deviation of τ_1_ and τ_2_ were extracted from the corresponding calibration model fit and used to define normal prior distributions for the evaluation trial:

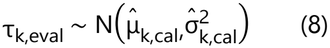

where k ∈ {1,2}, and μ̂_k,cal_ and σ̂_k,cal_ represent the posterior mean and standard deviation estimated from the calibration trial. These priors were subject to the parameter constraints specified in the Stan model.

For the no-calibration condition, generic priors of τ_1_ ∼ N(10,5^2^) and τ_2_ ∼ N(40,25^2^) were used. All other model parameters retained their generic priors across calibration and evaluation conditions.

The calibration posterior distributions were summarized by their means and standard deviations rather than transferred in their entirety. Thus, the evaluation model incorporated individualized information about the location and dispersion of each time constant’s calibration posterior without preserving its complete distributional shape.

### 6.6 Sustained-CIW stopping analysis

As a supplementary analysis, we evaluated a retrospective sustained-CIW stopping criterion, defined as the earliest evaluation duration at which CIW fell below the specified threshold and remained below that threshold for all subsequent evaluated durations. Unlike the first-crossing and two-consecutive criteria presented in the main manuscript, this approach required knowledge of future observations and therefore could not be implemented prospectively.

Using the unadjusted CIW threshold of 1.5 ml·min^−1^·kg^−1^, 554 of 600 (92.3%) simulated individual–calibration combinations reached the sustained stopping criterion within 300 seconds, compared with 589 (98.2%) using the empirically calibrated threshold of 2.3 ml·min^−1^·kg^−1^. The calibrated threshold reduced the median (IQR) required evaluation duration from 130 (80–190) seconds to 100 (70–160) seconds. However, the proportion of estimates meeting the acceptable-error threshold at stopping decreased from 99.5% to 96.8%, corresponding to an increase in premature stopping from 0.5% to 3.2% (Table 4).

**Table 4.** Performance of the CIW stopping criteria across all calibration conditions.

| **Measure** | **Unadjusted CIW** | **Calibrated CIW** |
|---|---|---|
| Reached stopping criterion | 554/600 (92.3%) | 589/600 (98.2%) |
| Evaluation duration, median (IQR), s | 130 (80–190) | 100 (70–160) |
| Accurate estimates at stopping | 551/554 (99.5%) | 570/589 (96.8%) |
| Premature stopping | 3/554 (0.5%) | 19/589 (3.2%) |

*Note: The sustained criterion required CIW to remain below the specified threshold for all subsequent evaluation durations. Accuracy and premature stopping were calculated among combinations reaching each criterion.*

These results demonstrate the tradeoff between testing duration and estimation accuracy when empirically calibrating the CIW threshold. The sustained-CIW analysis provides a retrospective comparison of threshold selection, whereas the primary analyses in the main manuscript evaluate stopping rules that rely only on observations available at the time of the stopping decision.

### 6.7 CIW Classification Performance

Pointwise classification performance of the unadjusted and regression-adjusted CIW thresholds was evaluated across all simulated calibration- and evaluation-trial duration combinations (Table 5). Unlike the stopping-rule analyses, this analysis evaluated whether each individual model fit would be classified as sufficiently accurate based on its CIW, without considering the sequence of CIW values across evaluation durations.

**Table 5.** Pointwise CIW classification performance.

| **Measure** | **Unadjusted CIW** | **Calibrated CIW** |
|---|---|---|
| True positives | 9313 | 11426 |
| False positives | 5 | 34 |
| True negatives | 2066 | 2037 |
| False negatives | 5416 | 3303 |
| Accuracy | 67.7% | 80.1% |
| Sensitivity | 63.2% | 77.6% |
| Specificity | 99.8% | 98.4% |
| Positive predictive value | 99.9% | 99.7% |
| Negative predictive value | 27.6% | 38.1% |
| False positive rate | 0.2% | 1.6% |
| False negative rate | 36.8% | 22.4% |

A positive classification indicated that CIW was below the specified threshold, suggesting that sufficient data had been collected. True positives represented estimates that met both the CIW criterion and the prespecified acceptable-error threshold. False positives represented estimates meeting the CIW criterion despite their true absolute SS_w_ error exceeding the acceptable threshold. Conversely, false negatives represented estimates that were already sufficiently accurate but did not meet the CIW criterion, potentially resulting in unnecessary additional testing.

The regression-adjusted threshold improved overall classification accuracy and sensitivity while maintaining high specificity and positive predictive value. This reflects a less restrictive CIW criterion that correctly identified a greater proportion of sufficiently accurate estimates, while allowing some additional false-positive classifications. These results provide a complementary assessment of the relationship between posterior uncertainty and estimation accuracy, separate from the stopping-rule performance reported in the main manuscript and the sustained-CIW analysis presented in the preceding section.

## Notes

### Competing Interest Statement

The authors have declared no competing interest.

## References

1. Adeyeri B, Thomas SA, Arellano CJ. A simple method reveals minimum time required to quantify steady-rate metabolism and net cost of transport for human walking. Journal of Experimental Biology. 2022;225: jeb244471. doi:10.1242/jeb.244471

2. Arellano CJ, McReynolds OB, Thomas SA. A low-cost method for carrying loads during human walking. Journal of Experimental Biology. 2020;223: jeb216119. doi:10.1242/jeb.216119

3. Keefer DJ, Tseh W, Caputo JL, Apperson K, McGreal S, Morgan DW. Comparison of direct and indirect measures of walking energy expenditure in children with hemiplegic cerebral palsy. Developmental Medicine & Child Neurology. 2004;46: 320–324. doi:10.1017/s0012162204000520

4. Schwartz MH. Protocol changes can improve the reliability of net oxygen cost data. Gait & Posture. 2007;26: 494–500. doi:10.1016/j.gaitpost.2007.07.014

5. Waterval NFJ, Brehm M-A, Harlaar J, Nollet F. Individual stiffness optimization of dorsal leaf spring ankle–foot orthoses in people with calf muscle weakness is superior to standard bodyweight-based recommendations. Journal of NeuroEngineering and Rehabilitation. 2021;18: 97. doi:10.1186/s12984-021-00890-8

6. Eddison N, Chockalingam N. The effect of tuning ankle foot orthoses–footwear combination on the gait parameters of children with cerebral palsy. Prosthetics and Orthotics International. 2013;37: 95–107. doi:10.1177/0309364612450706

7. Collins SH, Wiggin MB, Sawicki GS. Reducing the energy cost of human walking using an unpowered exoskeleton. Nature. 2015;522: 212–215. doi:10.1038/nature14288

8. Zelik KE, Collins SH, Adamczyk PG, Segal AD, Klute GK, Morgenroth DC, et al. Systematic variation of prosthetic foot spring affects center-of-mass mechanics and metabolic cost during walking. IEEE Transactions on Neural Systems and Rehabilitation Engineering. 2011;19: 411–419. doi:10.1109/TNSRE.2011.2159018

9. Zhang J, Fiers P, Witte KA, Jackson RW, Poggensee KL, Atkeson CG, et al. Human-in-the-loop optimization of exoskeleton assistance during walking. Science. 2017;356: 1280– 1284. doi:10.1126/science.aal5054

10. Selinger JC, Donelan JM. Estimating instantaneous energetic cost during non-steady-state gait. Journal of Applied Physiology. 2014;117: 1406–1415. doi:10.1152/japplphysiol.00445.2014

11. Felt W, Selinger JC, Donelan JM, Remy CD. “Body-In-The-Loop”: Optimizing device parameters using measures of instantaneous energetic cost. PLOS ONE. 2015;10. doi:10.1371/journal.pone.0135342

12. Poole DC, Jones AM. Oxygen Uptake Kinetics. Comprehensive Physiology. 2012;2: 933–996. doi:10.1002/j.2040-4603.2012.tb00419.x

13. Ozyener F, Rossiter HB, Ward SA, Whipp BJ. Influence of exercise intensity on the on- and off-transient kinetics of pulmonary oxygen uptake in humans. The Journal of Physiology. 2001;533: 891–902. doi:10.1111/j.1469-7793.2001.t01-1-00891.x

14. Bell C, Paterson DH, Kowalchuk JM, Padilla J, Cunningham DA. A comparison of modelling techniques used to characterise oxygen uptake kinetics during the on-transient of exercise. Experimental Physiology. 2001;86: 667–676. doi:10.1113/eph8602150

15. McNulty CR, Robergs RA. New Methods for Processing and Quantifying VO2 Kinetics to Steady State: VO2 Onset Kinetics. Frontiers in Physiology. 2017;8. doi:10.3389/fphys.2017.00740

16. Gill PK, Donelan JM, Steele KM, Schwartz MH, Ries AJ. Quantifying altered oxygen kinetics and reducing metabolic test times for children with cerebral palsy: A dual-exponential Bayesian modeling approach. Journal of Applied Physiology. 2025;138: 1239–1250. doi:10.1152/japplphysiol.01013.2024

17. Koller JR, Gates DH, Ferris DP, Remy CD. Confidence in the curve: Establishing instantaneous cost mapping techniques using bilateral ankle exoskeletons. Journal of Applied Physiology. 2017;122: 242–252. doi:10.1152/japplphysiol.00710.2016

18. Harshe K, Conner BC, Lerner ZF. Predicting Steady-State Metabolic Power in Cerebral Palsy, Stroke, and the Elderly During Walking With and Without Assistive Devices: Predicting Steady-State Metabolic Power. Annals of biomedical engineering. 2025;53: 99– 108. doi:10.1007/s10439-024-03614-w

19. Alwan A, Srinivasan M. James–Stein Estimator Improves Accuracy and Sample Efficiency in Human Kinematic and Metabolic Data. Annals of Biomedical Engineering. 2025;53: 1604– 1614. doi:10.1007/s10439-025-03718-x

20. Darter BJ, Rodriguez KM, Wilken JM. Test–Retest Reliability and Minimum Detectable Change Using the K4b2: Oxygen Consumption, Gait Efficiency, and Heart Rate for Healthy Adults During Submaximal Walking. Research Quarterly for Exercise and Sport. 2013;84: 223–231. doi:10.1080/02701367.2013.784720

21. Morris TP, White IR, Crowther MJ. Using simulation studies to evaluate statistical methods. Statistics in Medicine. 2019;38: 2074–2102. doi:10.1002/sim.8086

